# Subtype-Specific m⁶A Landscapes Reveal Molecular Heterogeneity in Pancreatic Cancer

**DOI:** 10.64898/2026.11.30.770128

**Authors:** Sikun Meng, Tomoaki Hara, Hiroe Seto, Michio Yamamoto, Yoshiko Saito, Kana Inoue, Yaeko Watanabe, Ayako Nagai, Yasuko Arao, Miyuki Kusumoto, Masamitsu Konno, Taroh Satoh, Hidetoshi Eguchi, Masaki Mori, Hideshi Ishii

## Abstract

Pancreatic cancer is a highly refractory malignancy with a poor prognosis, and the efficacy of current treatments is often limited. It comprises molecular subtypes, including classical and basal-like tumors, which differ in prognosis and chemotherapy responsiveness. Characterizing subtype-specific molecular profiles may help identify diagnostic markers and therapeutic targets. Here, we analyzed gene expression and m^6^A-modified RNA in 26 pancreatic cancer specimens to investigate N6-methyladenosine (m^6^A) patterns across molecular subtypes. Transcriptomic analysis classified the tumors into three subtypes: basal, classical, and neutral, each displaying distinct Hallmark pathway profiles. Subtype-specific m^6^A enrichment patterns were also observed, with both unique and shared RNA molecules showing high m^6^A enrichment across subtypes. In addition, the associations between m6A modification and Hallmark pathway-related transcriptomic profiles appeared to differ among subtypes. These data provide a resource for exploring subtype-dependent m^6^A patterns and suggest that m^6^A-associated regulation of gene expression may be related to the molecular heterogeneity of pancreatic cancer.

## Introduction

Pancreatic ductal adenocarcinoma (PDAC) is a highly heterogeneous malignancy characterized by substantial intertumoral variation in gene expression, biological behavior, and therapeutic response. Transcriptomic analyses have identified distinct molecular subtypes of PDAC, providing a framework for understanding this heterogeneity and its clinical implications^1,2^. Among these classifications, the classical and basal-like subtypes have emerged as two major tumor-intrinsic phenotypes^3^.

The classical subtype is generally characterized by the expression of genes associated with epithelial differentiation, whereas the basal-like subtype exhibits a less differentiated transcriptional program and is associated with more aggressive tumor biology^4^. Multiple studies have reported that basal-like tumors are associated with poorer clinical outcomes than classical tumors, supporting the prognostic relevance of molecular subtyping in PDAC^5,6^.

Furthermore, N6-methyladenosine (m^6^A) has attracted attention as an important regulator of gene expression in pancreatic cancer. N6-methyladenosine (m^6^A) is one of the most abundant internal modifications of eukaryotic mRNAs and plays an important role in post-transcriptional gene regulation by influencing RNA stability, splicing, localization, and translation. The cellular m^6^A landscape is dynamically regulated by methyltransferases (writers), demethylases (erasers), and m^6^A-binding proteins (readers). Dysregulation of these regulatory factors has been implicated in the development and progression of pancreatic ductal adenocarcinoma (PDAC), the predominant form of pancreatic cancer^7, 8^.

Several studies have demonstrated that m^6^A modification contributes to pancreatic cancer progression through the regulation of oncogenic transcripts. METTL3 promotes pancreatic cancer cell proliferation and invasion and facilitates tumor growth and metastasis by enhancing the m^6^A-dependent stability of E2F5 mRNA^9^. Furthermore, METTL3-mediated m^6^A modification of DDX23 mRNA promotes PDAC progression and gemcitabine resistance through YTHDF1-dependent regulation and activation of PI3K/AKT signaling^10^. Beyond mRNA regulation, m^6^A modification of super-enhancer RNAs has been shown to influence chromatin accessibility and oncogene transcription, suggesting that m^6^A may regulate gene expression through multiple molecular mechanisms^11^. In addition, in pancreatic acinar cell carcinoma, a rare malignancy, increased m^6^A modification has been shown to promote tumor progression independently of KRAS mutations^12^. Conversely, m^6^A regulation can also exert tumor-suppressive effects in pancreatic cancer. ALKBH5 suppresses pancreatic cancer cell migration and invasion by regulating iron metabolism-related genes, including FBXL5^13^. In addition, METTL3-mediated m^6^A modification can promote the accumulation of endogenous double-stranded RNA, activate innate immune signaling, and enhance antitumor immunity in PDAC^14^. Collectively, these findings indicate that m^6^A modification is involved in multiple aspects of pancreatic cancer biology, including tumor growth, metastasis, chemotherapy resistance, chromatin regulation, and antitumor immunity. However, the relationship between m^6^A enrichment and gene expression across distinct molecular subtypes of pancreatic cancer remains insufficiently characterized.

In this study, we performed RNA sequencing (RNA-seq) and methylated RNA immunoprecipitation sequencing (MeRIP-seq) on 26 surgically resected pancreatic cancer specimens. Based on transcriptomic profiling, the tumors were classified into three subtypes: classical, basal-like, and neutral. We then characterized the m^6^A modification patterns associated with each subtype. Our results revealed distinct m^6^A modification patterns among the three subtypes, suggesting that m^6^A modification may be associated with the molecular differences underlying the classical, basal-like, and neutral subtypes of pancreatic cancer. Therefore, investigating subtype-specific m^6^A modification patterns in conjunction with transcriptomic profiles may provide new insights into the molecular heterogeneity of pancreatic cancer and its underlying regulatory mechanisms.

## Methods

### RNA Extraction

Pancreatic cancer tissue samples were homogenized in 1 mL of ISOGEN (NIPPON GENE). After adding 0.2 mL of chloroform, the homogenates were centrifuged to facilitate phase separation. Total RNA was then isolated from the aqueous phase by precipitation with isopropanol.

### Methylated RNA Immunoprecipitation (MeRIP)

For each immunoprecipitation, 1 μg of total RNA was mixed with 2 μL of an anti-N⁶-methyladenosine (m⁶A) antibody (D9D9W, Cell Signaling Technology, Inc., Cat. No. 56593) in 40 μL of 1× IP buffer containing 50 mM Tris-HCl (pH 7.4), 750 mM NaCl, and 0.5% Igepal CA-630. The mixture was incubated at 4 °C for 2 h with gentle rotation. Subsequently, 5 μL of Bio-Rad SureBeads™ Protein G magnetic beads, pre-equilibrated with IP buffer, was added to each reaction, and the samples were incubated overnight (16 h) at 4 °C with rotation. The beads were then collected using a magnetic rack and washed three times with 0.5 mL of 1× IP buffer. To recover the immunoprecipitated RNA, the beads were resuspended in 20 μL of RNase-free water and heated at 60 °C for 5 min, followed by immediate cooling on ice. The supernatants were collected after magnetic separation and stored at −80 °C until further analysis.

### RNA-seq and MeRIP-seq Analysis

Input RNA and immunoprecipitated RNA (RIP RNA) samples were submitted to the University of Tokyo Center for Frontier Sciences, one of the Integrated Information Analysis Groups of the Platform for Advanced Genome Science (PAGS), for RNA-seq and MeRIP-seq. Sequencing was performed using the NovaSeq SP platform, and the resulting FASTQ files were obtained for downstream analysis. Read mapping and gene expression quantification were conducted using the Rhelixa RNA-seq pipeline (Rhelixa Inc.) on the supercomputer system at the National Institute of Genetics (NIG), Japan. The quality of the FASTQ files was evaluated using FastQC, and low-quality sequences were trimmed using Trimmomatic. The processed reads were aligned to the human reference genome using HISAT2. The resulting SAM files were converted to BAM format using SAMtools, and gene-level read counts were quantified with featureCounts. Differential gene expression analysis was performed using the DESeq2 package in R, and pathway enrichment analysis was conducted using clusterProfiler. Genome-wide m⁶A peak identification and analysis were carried out using the exomePeak2 package in R.

### Gene set variation analysis (GSVA)

GSVA was performed using the GSVA R package to evaluate pathway-level enrichment across individual samples. Raw count matrices obtained from RNA-seq and MeRIP-seq were processed independently. Genes with at least 10 counts in at least two samples were retained for downstream analysis. Count data were normalized using size factors estimated by the DESeq2 package, followed by variance-stabilizing transformation (VST) using the vst() function with blind = TRUE. Ensembl gene identifiers were converted to gene symbols using the org.Hs.eg.db annotation database, and duplicate gene symbols were consolidated by summing their expression values. Hallmark gene sets were obtained from the Molecular Signatures Database (MSigDB) using the msigdbr R package (collection H). Genes common to the input expression matrix and the Hallmark gene sets were retained, and gene sets containing fewer than 10 genes were excluded. GSVA scores were calculated using the gsvaParam() and gsva() functions of the GSVA package, with a Gaussian kernel (kcdf = “Gaussian”). The resulting sample-wise enrichment scores were used for subsequent comparisons of pathway-associated patterns among the molecular subtypes.

### Cell-type marker score analysis

To characterize the cellular composition-associated gene expression patterns in tumor tissues, cell-type marker scores were calculated based on the expression of predefined marker genes. Marker gene sets were defined for T cells (CD3D, CD3E, CD2, and TRAC), CD8+ T cells (CD8A, CD8B, GZMB, and PRF1), regulatory T cells (FOXP3, IL2RA, and CTLA4), natural killer (NK) cells (NKG7, GNLY, and KLRD1), macrophages (CD68, C1QA, C1QB, and CSF1R), fibroblasts (COL1A1, COL1A2, DCN, and LUM), cancer-associated fibroblasts (CAFs; FAP, ACTA2, COL3A1, and POSTN), endothelial cells (PECAM1, VWF, and EMCN), B cells (CD79A, MS4A1, and CD74), and tumor epithelial cells (EPCAM, KRT8, KRT18, and KRT19). Gene expression values were standardized across samples for each gene using Z-score transformation. For each sample, the cell-type marker score was calculated as the mean Z-score of the corresponding marker genes detected in the expression matrix. Genes with zero variance or non-finite values across samples were excluded from the calculation. These scores were used to assess relative differences in cell-type-associated gene expression patterns among tumor samples. Heatmaps were generated using the pheatmap R package.

### Calculation of Classical and Basal-like subtype scores

To characterize the molecular subtypes of pancreatic ductal adenocarcinoma (PDAC), Classical and Basal-like subtype scores were calculated based on the expression of subtype-associated marker genes. The Classical signature consisted of GATA6, TFF1, CLDN18, HNF4A, HNF1A, AGR2, KRT20, CDX2, and REG4, whereas the Basal-like signature consisted of KRT5, KRT6A, KRT14, S100A2, TP63, KRT17, SNAI2, EGFR, HMGA2, MUC16, and SLC2A1. Gene expression values obtained from RNA-seq data following variance-stabilizing transformation were standardized across all samples using Z-score transformation for each gene. The Classical and Basal-like scores for each sample were calculated as the mean Z-scores of the corresponding marker genes. The difference between the two scores (Classical score minus Basal-like score) was also calculated to evaluate the relative predominance of each molecular subtype-associated expression signature. Based on the scatter plot of the Classical and Basal-like signature scores, PDAC samples were classified into three groups according to their positions relative to the diagonal line (Basal-like score = Classical score). Samples located above the diagonal line, indicating a higher Basal-like score than Classical score, were classified as Basal-like. Conversely, samples located below the diagonal line, indicating a higher Classical score than Basal-like score, were classified as Classical. Samples located close to the diagonal line, for which neither signature showed clear predominance, were classified as Neutral.

### Patient eligibility

A total of 26 cases who were diagnosed as patients with pancreatic cancer at Osaka University Hospital (Osaka, Japan) from December 2011 to February 2019 were included in the present study.

## Statistical Analysis

Differential gene expression analysis of high-throughput sequencing data was performed using the DESeq2 package in R. P values were adjusted for multiple testing using the Benjamini–Hochberg (BH) method, and genes with an adjusted P value (padj) of less than 0.05 were considered significantly differentially expressed. Functional enrichment analyses were performed using the clusterProfiler package. Multiple-testing correction was performed using the BH method, and adjusted P values were used to evaluate statistical significance. All bioinformatics analyses were performed using established R packages, including DESeq2, clusterProfiler, and exomePeak2.

## Results

### Pancreatic cancer can be divided into three distinct molecular subtypes: basal, classical, and neutral

To characterize gene expression in pancreatic cancer, RNA was extracted from clinical samples obtained from 26 patients with pancreatic cancer, followed by RNA sequencing (RNA-seq). Principal component analysis (PCA) was performed to assess gene expression patterns across samples. Most samples were distributed relatively close to one another in the PCA plot (Fig. 1a). Pairwise correlation analysis revealed relatively strong correlations in samples 4, 6, 11, 14, 15, 18, 19, 20, and 24 compared with the other samples, whereas samples 5, 7, 8, 17, 21, 22, and 26 exhibited relatively weak correlations (Fig. 1b). Analysis of the top 100 highly expressed genes revealed similar expression patterns among samples 1, 2, 3, 4, 6, 9, 11, and 25, as well as among samples 14, 15, 17, 18, 19, 20, 21, 22, and 26 (Fig. S1). Next, 14 Hallmark gene sets associated with tumor growth and progression were analyzed in each sample: DNA_REPAIR, P53_PATHWAY, TNFA_SIGNALING_VIA_NFKB, GLYCOLYSIS, HYPOXIA, APOPTOSIS, MYC_TARGETS_V1, OXIDATIVE_PHOSPHORYLATION, INTERFERON_GAMMA_RESPONSE, PI3K_AKT_MTOR_SIGNALING, E2F_TARGETS, G2M_CHECKPOINT, EPITHELIAL_MESENCHYMAL_TRANSITION, and ANGIOGENESIS. The analysis revealed diverse Gene Set Variation Analysis (GSVA) score patterns across individual samples (Fig. 1c). Notably, samples 14, 15, 18, 19, and 20 exhibited relatively high scores across a greater number of Hallmark gene sets than the other samples. The variation in GSVA scores among samples for individual Hallmark gene sets suggested substantial intertumoral heterogeneity in these transcriptional programs. To investigate the representation of non-tumor cell populations in the tumor microenvironment, the expression of marker genes for different cell types was examined. The expression patterns varied across samples, with certain samples showing relatively high expression of specific cell-type markers (Fig. S2). Cell-type scores were then calculated based on gene expression profiles, revealing differences in the representation of non-tumor cell populations among samples, with some samples exhibiting higher scores for these cell populations than others (Fig. 1d). To determine whether each sample exhibited a Classical or Basal-like transcriptional phenotype, the expression of Classical and Basal markers was examined. The results revealed distinct expression patterns among individual samples (Fig. 1e). Subsequently, gene expression-based scores were calculated to distinguish between the Classical and Basal-like phenotypes. Based on these scores, the samples were classified into three groups: Classical, Basal, and Neutral (Fig. 1f).

**Fig. 1.**
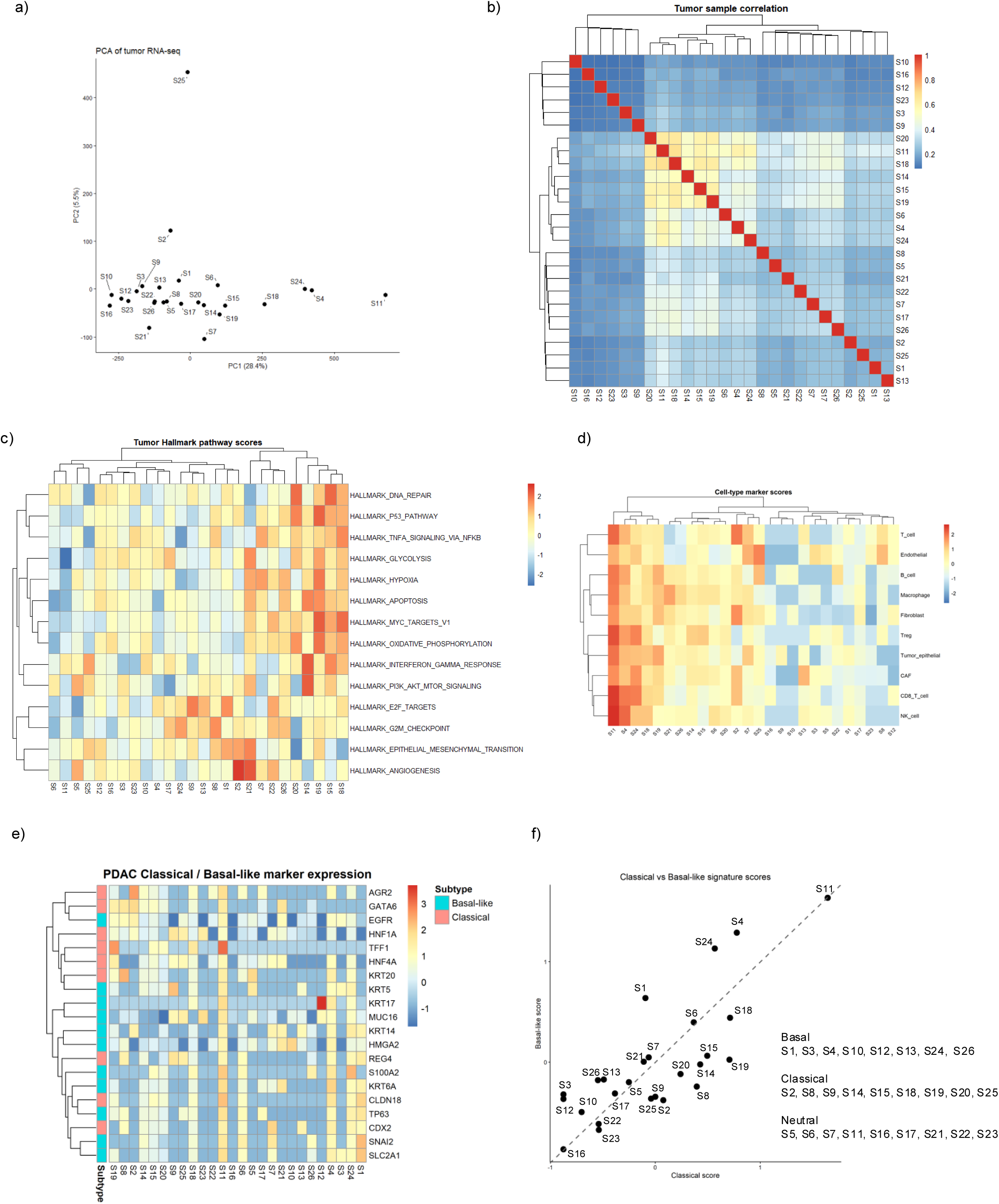
Transcriptomic characterization and molecular subtype classification of pancreatic cancer. **(a)** Principal component analysis (PCA) of RNA-seq data from 26 clinical pancreatic cancer samples, showing the distribution of samples based on their gene expression profiles. **(b)** Pairwise correlation analysis of gene expression across the 26 samples. **(c)** Gene set variation analysis (GSVA) scores for 14 Hallmark gene sets associated with tumor growth and progression across the 26 samples. **(d)** Cell-type scores calculated from the expression of marker genes to characterize the representation of non-tumor cell populations in the tumor microenvironment. **(e)** Expression patterns of Classical and Basal-like marker genes across the 26 samples. **(f)** Classification of pancreatic cancer samples into Classical, Basal, and Neutral groups based on gene expression-derived Classical and Basal-like scores.

### Hallmark gene set variation analysis across pancreatic cancer subtypes

GSVA was performed to characterize subtype-associated transcriptional programs across the Basal, Classical, and Neutral groups. The analysis revealed differences in the relative enrichment scores of several Hallmark gene sets among the three subtypes (Fig. 2). The Basal group showed relatively higher GSVA scores for cell cycle-associated gene sets, including E2F_TARGETS and G2M_CHECKPOINT, as well as WNT_BETA_CATENIN_SIGNALING and HEDGEHOG_SIGNALING. These patterns suggest that the Basal group may be characterized by distinct proliferative and developmental signaling programs. The Classical group exhibited relatively higher scores for several metabolic and growth-associated gene sets, including GLYCOLYSIS, OXIDATIVE_PHOSPHORYLATION, FATTY_ACID_METABOLISM, MYC_TARGETS_V1, MYC_TARGETS_V2, MTORC1_SIGNALING, and PI3K_AKT_MTOR_SIGNALING. In addition, immune- and inflammation-related gene sets, including INTERFERON_ALPHA_RESPONSE, INTERFERON_GAMMA_RESPONSE, and TNFA_SIGNALING_VIA_NFKB, showed relatively higher scores in this group. These findings indicate that the Classical group displays a distinct transcriptional profile involving metabolic processes, growth-associated signaling, and inflammatory responses. The Neutral group showed relatively higher scores for ANGIOGENESIS and PROTEIN_SECRETION, together with higher scores for selected metabolic gene sets, including CHOLESTEROL_HOMEOSTASIS and XENOBIOTIC_METABOLISM. These results suggest differences in angiogenesis-associated and cellular metabolic or secretory programs in the Neutral group. Other Hallmark gene sets, including EPITHELIAL_MESENCHYMAL_TRANSITION, MITOTIC_SPINDLE, and SPERMATOGENESIS, showed less pronounced differences among the three groups based on visual inspection of the distributions. Overall, GSVA revealed distinct patterns of Hallmark gene set enrichment across the three pancreatic cancer subtypes, with the Basal group showing relatively higher cell cycle-associated scores, the Classical group exhibiting higher scores for multiple metabolic, growth-associated, and inflammatory gene sets, and the Neutral group displaying relatively higher angiogenesis- and protein secretion-associated scores.

**Fig. 2.**
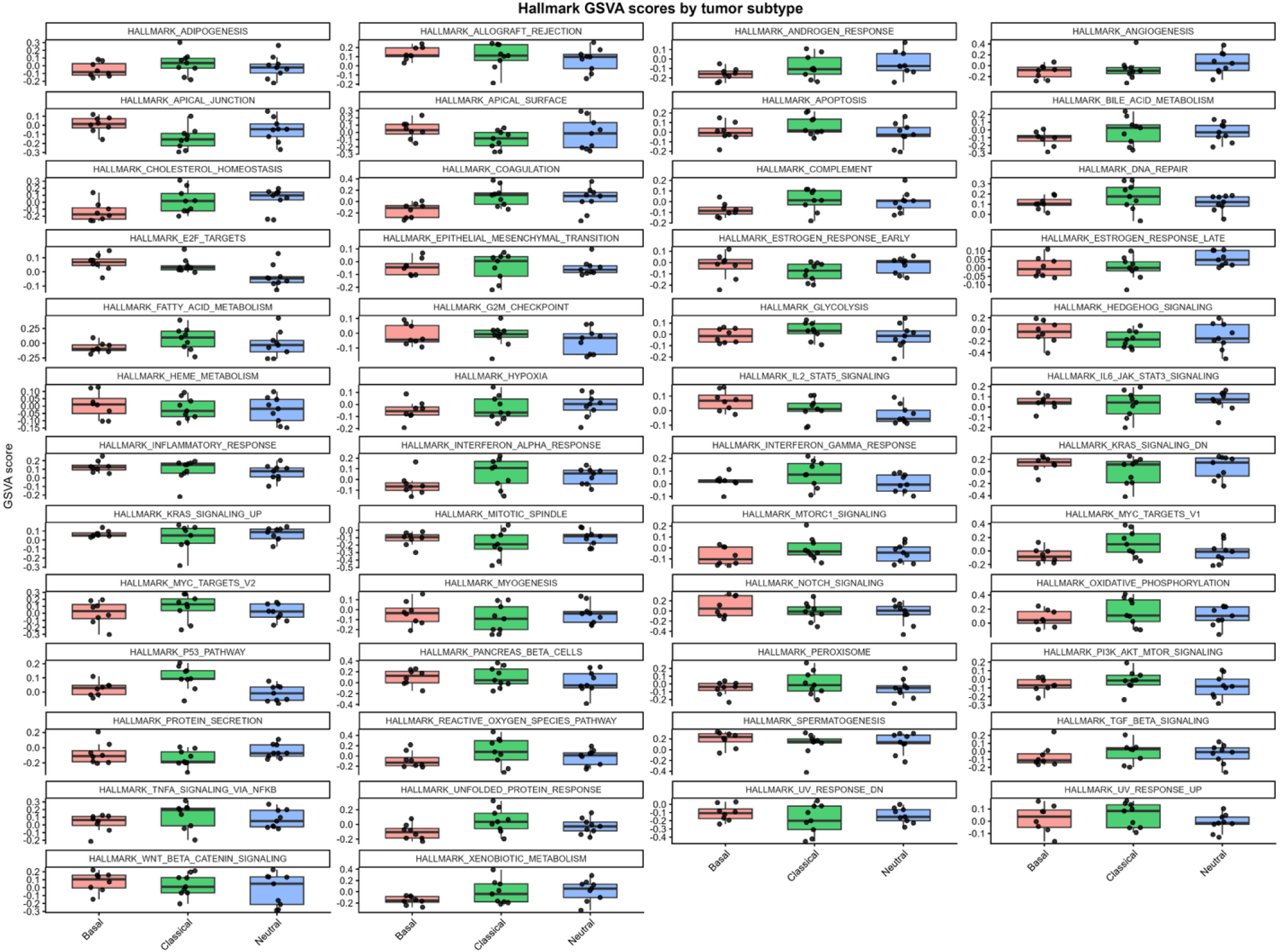
Hallmark gene set enrichment profiles across pancreatic cancer subtypes. Gene set variation analysis (GSVA) was performed to characterize Hallmark gene set enrichment across the Basal, Classical, and Neutral pancreatic cancer subtypes. Each dot represents one sample.

To further evaluate the differences in GSVA scores among the subtypes shown in Fig. 2, we performed an effect size analysis using Hedges’ g (Fig. 3S). In the Classical vs. Basal-like comparison, the 95% confidence intervals (CIs) were entirely above zero for P53_PATHWAY, UNFOLDED_PROTEIN_RESPONSE, and COAGULATION, indicating higher GSVA scores in the Classical subtype. In contrast, the 95% CIs were entirely below zero for APICAL_SURFACE and APICAL_JUNCTION, indicating higher scores in the Basal-like subtype. In the Classical vs. Neutral comparison, P53_PATHWAY and E2F_TARGETS showed 95% CIs entirely above zero, indicating higher GSVA scores in the Classical subtype. No Hallmark gene sets showed 95% CIs entirely below zero. In the Basal-like vs. Neutral comparison, the 95% CIs were entirely above zero for E2F_TARGETS and IL2_STAT5_SIGNALING, indicating higher GSVA scores in the Basal-like subtype. Conversely, the 95% CIs were entirely below zero for CHOLESTEROL_HOMEOSTASIS, XENOBIOTIC_METABOLISM, and ANDROGEN_RESPONSE, indicating higher scores in the Neutral subtype. These findings suggest that several Hallmark gene sets may exhibit distinct differences in pathway-associated scores among the PDAC subtypes.

**Fig. 3.**
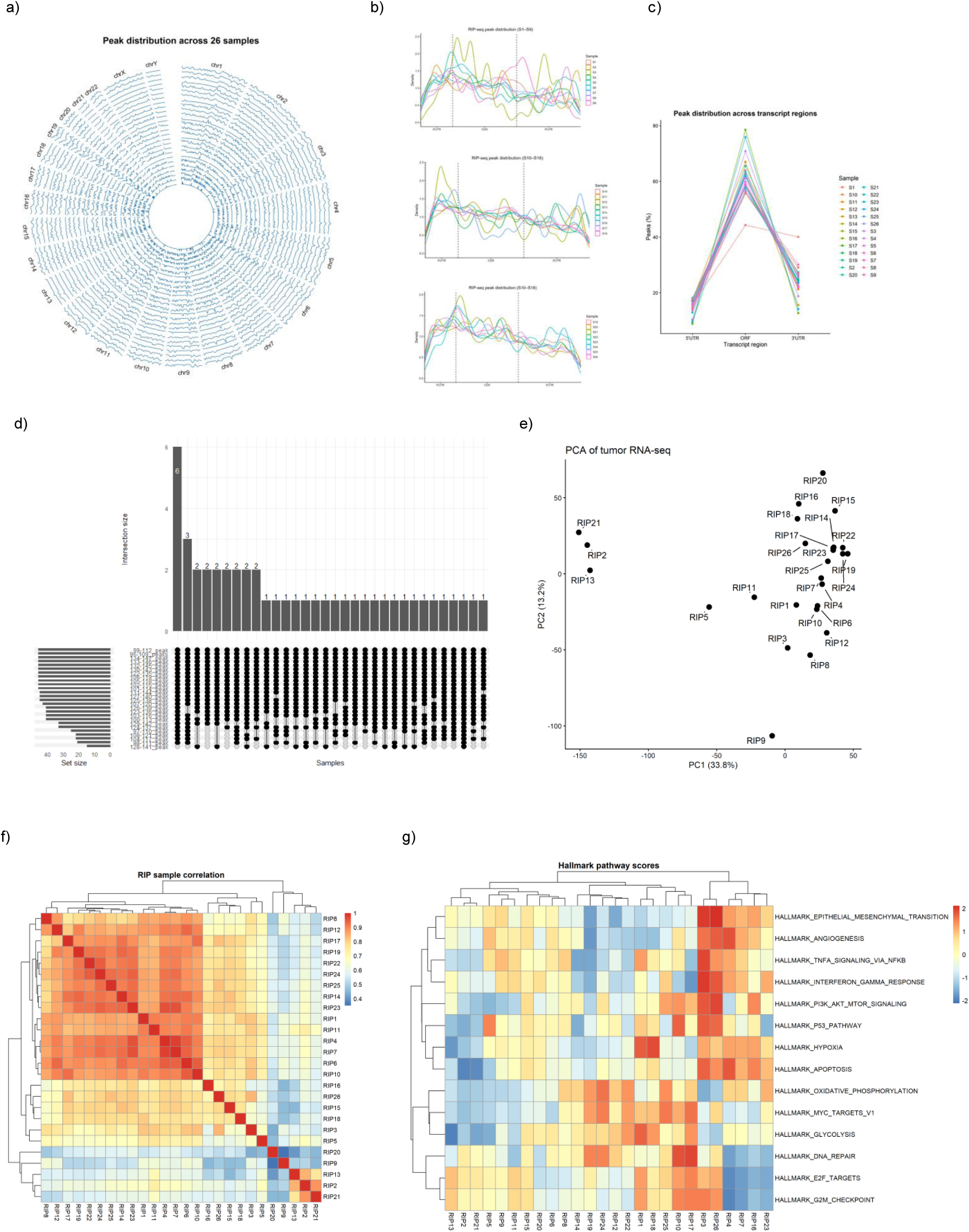
Intertumoral heterogeneity and shared features of m^6^A-associated RNA profiles in pancreatic cancer. **(a)** Chromosomal distribution of MeRIP-seq peaks across 26 pancreatic cancer samples. **(b)** Distribution of MeRIP-seq peaks across the 5′ untranslated region (5′ UTR), coding sequence (CDS), and 3′ untranslated region (3′ UTR). **(c)** Proportion of peaks assigned to each region. **(d)** Overlap analysis of MeRIP-seq peaks across the 26 samples, identifying 46 peaks shared by at least 20 samples. **(e)** Principal component analysis (PCA) of MeRIP-seq profiles, illustrating variation in peak patterns among individual samples. **(f)** Pairwise correlation analysis of MeRIP-seq profiles, revealing relatively strong correlations among a subset of samples. **(g)** Heatmap of enrichment scores for 14 cancer progression-associated Hallmark gene sets across the 26 samples.

### The m^6^A-modified RNA profiles vary among individual samples, although some exhibit correlations with one another

To characterize the distribution of m^6^A-modified RNAs in individual pancreatic cancer samples, methylated RNA immunoprecipitation sequencing (MeRIP-seq) was performed on 26 clinical samples. Analysis of peak distributions across chromosomes revealed inter-sample variability in peak patterns. However, relatively strong peak signals were observed on chromosome 19 in all 26 samples (Fig. 3a). The genomic distribution of peaks across the 5′ untranslated region (5′ UTR), coding sequence (CDS), and 3′ untranslated region (3′ UTR) was subsequently examined. Peaks were distributed across all three regions, with the highest proportion detected in the CDS (Fig. 3b and 3c). Analysis of peak overlap among samples identified 46 peaks shared by at least 20 of the 26 samples (Fig. 3d). PCA of the samples based on their MeRIP-seq profiles revealed a broad distribution, indicating variation in peak patterns among individual samples (Fig. 3e). Pairwise correlation analysis further revealed relatively strong correlations among samples 1, 4, 6, 7, 8, 10, 11, 12, 14, 17, 19, 22, 23, 24, and 25 (Fig. 3f). Furthermore, analysis of 14 Hallmark gene sets associated with cancer progression revealed relatively high scores across multiple Hallmark gene sets in samples 3, 4, 7, 16, 23, and 26 (Fig. 3g). Collectively, these results indicate that although a subset of m^6^A-associated peaks is shared across multiple pancreatic cancer samples, the overall distribution of MeRIP-seq peaks and Hallmark-associated scores varies among individual samples, suggesting substantial intertumoral heterogeneity in m^6^A-associated RNA profiles.

### Hallmark gene set analysis of RIP-seq data across pancreatic cancer subtypes

Hallmark gene set variation analysis (GSVA) was performed using RIP-seq data to investigate differences in gene set-associated signals among the Basal, Classical, and Neutral subtypes of pancreatic cancer (Fig. 4). The analysis revealed heterogeneous score distributions across the three subtypes, with distinct patterns observed among several Hallmark gene sets. The Basal group showed relatively high scores for several cell cycle-associated gene sets, including E2F_TARGETS and G2M_CHECKPOINT, as well as DNA_REPAIR. In addition, immune- and inflammation-related gene sets, including INFLAMMATORY_RESPONSE, INTERFERON_ALPHA_RESPONSE, INTERFERON_GAMMA_RESPONSE, IL2_STAT5_SIGNALING, IL6_JAK_STAT3_SIGNALING, and TNFA_SIGNALING_VIA_NFKB, exhibited relatively high scores in the Basal group. HYPOXIA, ANGIOGENESIS, and EPITHELIAL_MESENCHYMAL_TRANSITION also showed relatively high scores in this group. The Classical group exhibited relatively high scores for selected metabolic and cellular process-related gene sets, including ADIPOGENESIS, CHOLESTEROL_HOMEOSTASIS, PEROXISOME, and UNFOLDED_PROTEIN_RESPONSE. Several other gene sets showed overlapping score distributions among the three subtypes, indicating that the differences were not uniform across all Hallmark gene sets. The Neutral group showed relatively high scores for selected gene sets, including FATTY_ACID_METABOLISM and WNT_BETA_CATENIN_SIGNALING. However, substantial overlap in score distributions was observed among the three groups for several Hallmark gene sets. Overall, RIP-seq-based Hallmark analysis revealed subtype-associated differences in gene set scores, particularly in cell cycle-associated, immune-related, metabolic, and stress response-related gene sets. These findings suggest that RIP-seq signals associated with distinct biological programs may vary among pancreatic cancer subtypes.

**Fig. 4.**
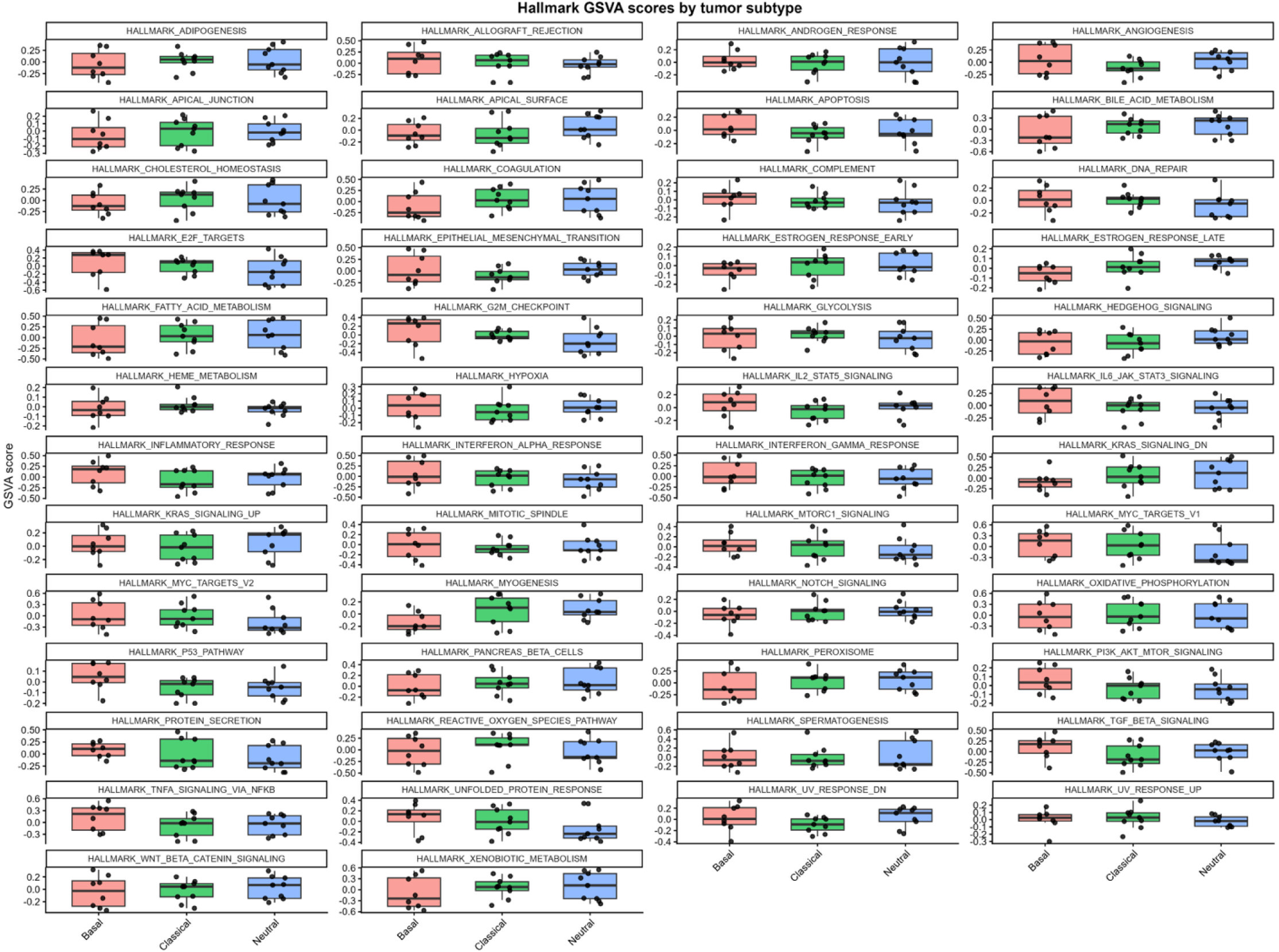
Hallmark gene set enrichment profiles derived from RIP-seq data across pancreatic cancer subtypes. Gene set variation analysis (GSVA) was performed using RIP-seq data to characterize Hallmark gene set-associated scores across the Basal, Classical, and Neutral pancreatic cancer subtypes. Each dot represents one sample.

To further evaluate the differences in GSVA scores among the subtypes shown in Fig. 4, we performed an effect size analysis using Hedges’ g (Supplementary Fig. 4S). Although many Hallmark gene sets showed 95% CIs that were shifted toward either positive or negative values in the Classical vs. Basal-like, Classical vs. Neutral, and Basal-like vs. Neutral comparisons, only two gene sets, MYOGENESIS and ESTROGEN_RESPONSE_LATE, showed 95% CIs entirely below zero in the Basal-like vs. Neutral comparison. These findings suggest that differences in pathway-associated GSVA scores among the subtypes were generally modest in the MeRIP-seq-derived data.

### Relationship between RNA-seq and RIP-seq Hallmark scores across pancreatic cancer subtypes

To investigate the relationship between transcriptional programs and RIP-seq signals, Hallmark GSVA scores derived from RNA-seq and RIP-seq data were compared across the Basal, Classical, and Neutral pancreatic cancer subtypes (Fig. 5). The scatter plots and subtype-specific regression lines revealed heterogeneous relationships between RNA-seq and RIP-seq scores across Hallmark gene sets and tumor subtypes. Several Hallmark gene sets showed positive trends between RNA-seq and RIP-seq scores across all three subtypes. These included MYC_TARGETS_V1, KRAS_SIGNALING_UP, KRAS_SIGNALING_DN, and IL2_STAT5_SIGNALING. In contrast, DNA_REPAIR, MITOTIC_SPINDLE, and UV_RESPONSE_DN showed negative trends across the three subtypes. Other Hallmark gene sets exhibited subtype-dependent patterns. For example, WNT_BETA_CATENIN_SIGNALING showed a positive trend in the Classical group but negative trends in the Basal and Neutral groups. NOTCH_SIGNALING showed negative and positive trends in the Basal and Classical/Neutral groups, respectively. PI3K_AKT_MTOR_SIGNALING also exhibited different trends across subtypes, with positive trends in the Basal and Classical groups and a negative trend in the Neutral group. Metabolism-related gene sets, including ADIPOGENESIS, CHOLESTEROL_HOMEOSTASIS, FATTY_ACID_METABOLISM, and XENOBIOTIC_METABOLISM, also showed differences in the relationships between RNA-seq and RIP-seq scores across subtypes. In addition, differences were observed in selected stress response and cellular process-related gene sets, including REACTIVE_OXYGEN_SPECIES_PATHWAY, UNFOLDED_PROTEIN_RESPONSE, PROTEIN_SECRETION, and MYOGENESIS. Spearman’s rank correlation coefficients and their corresponding 95% confidence intervals revealed several Hallmark gene sets with positive or negative trends, supporting the patterns observed in Fig. 5 (Fig. 6). Overall, these results suggest that the relationships between RNA-seq-based transcriptional signatures and RIP-seq-based signals vary among Hallmark gene sets and pancreatic cancer subtypes. These patterns highlight potential subtype-associated differences in the relationship between gene expression and RIP-seq enrichment.

**Fig. 5.**
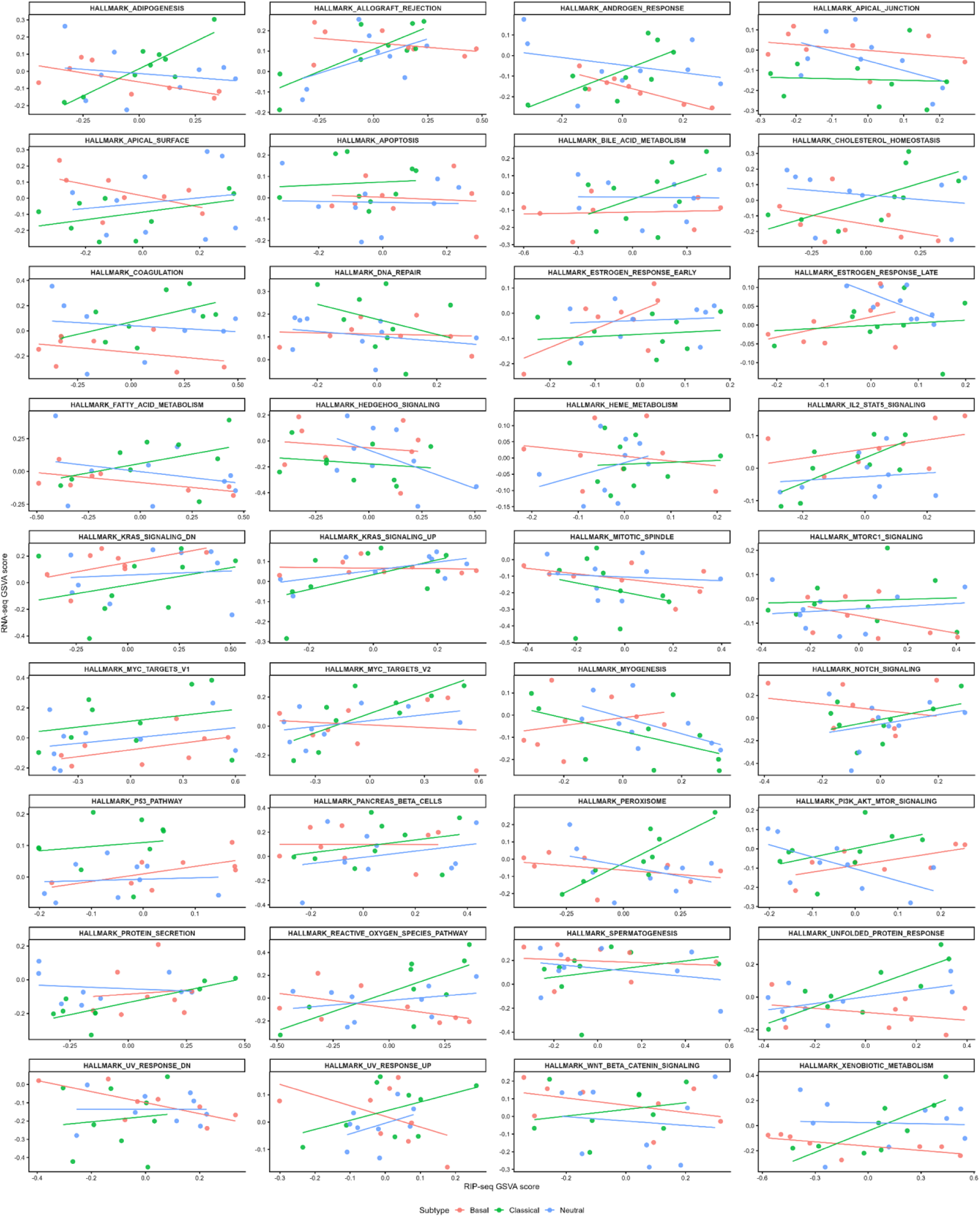
Relationships between RNA-seq- and RIP-seq-derived Hallmark GSVA scores across pancreatic cancer subtypes. Figure legend: Scatter plots showing the relationships between Hallmark gene set variation analysis (GSVA) scores derived from RNA-seq and RIP-seq data across the Basal, Classical, and Neutral pancreatic cancer subtypes. Each dot represents an individual sample, and subtype-specific regression lines indicate the direction of the relationship between RNA-seq and RIP-seq scores for each Hallmark gene set.

**Fig. 6.**
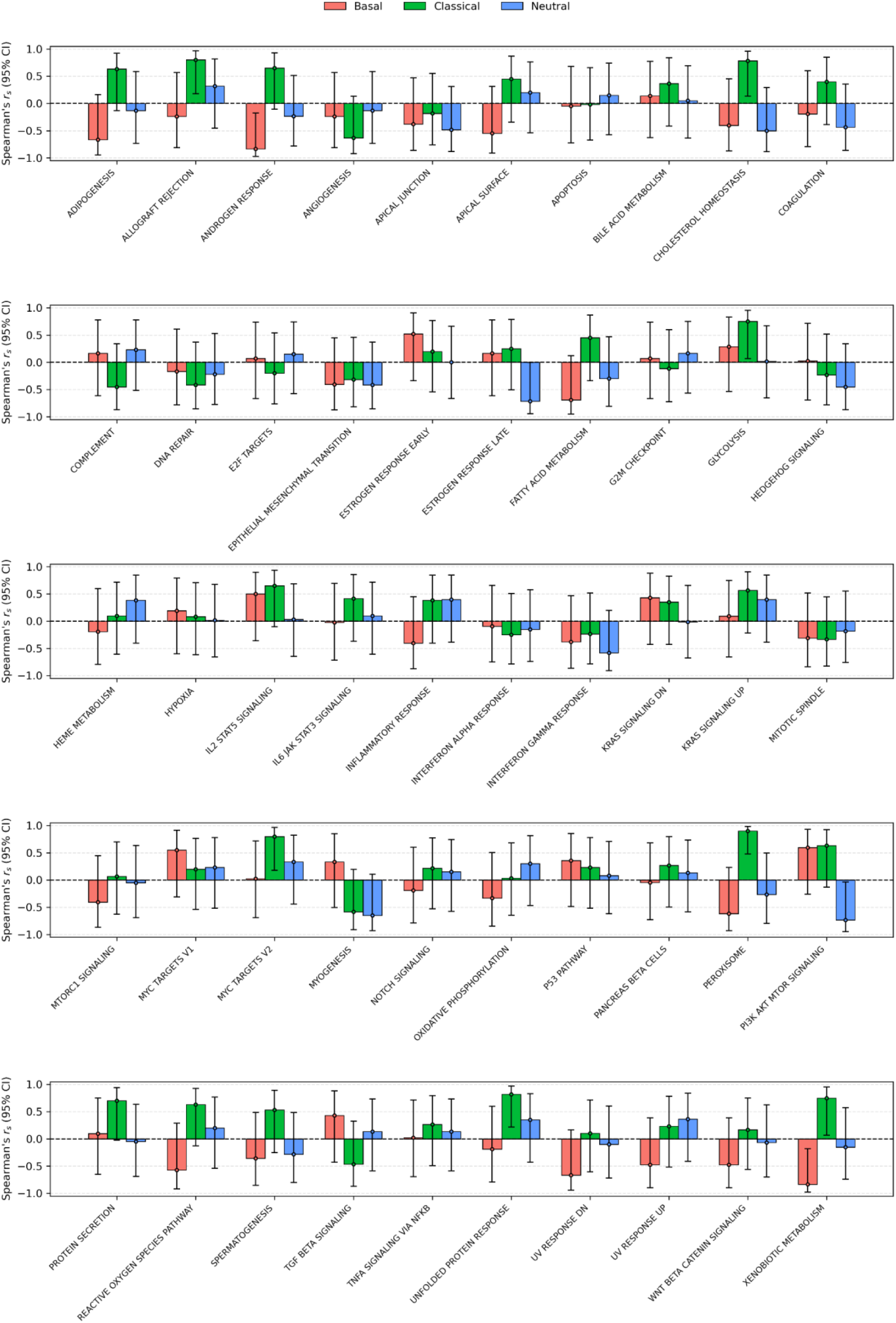
Spearman’s rank correlation analysis of RNA-seq- and RIP-seq-derived Hallmark GSVA scores across pancreatic cancer subtypes. Bar plots showing Spearman’s rank correlation coefficients (ρ) between Hallmark gene set variation analysis (GSVA) scores derived from RNA-seq and RIP-seq data for each pancreatic cancer subtype (Basal-like, Classical, and Neutral). Error bars indicate the corresponding 95% confidence intervals. Positive and negative correlation coefficients indicate positive and inverse associations, respectively, between RNA-seq- and RIP-seq-derived GSVA scores.

### Distinct m^6^A enrichment patterns are observed in each molecular subtype of pancreatic cancer

Analysis of m^6^A enrichment in individual samples using RNA-seq and MeRIP-seq data identified subtype-specific genes with high m^6^A enrichment in the Basal, Classical, and Neutral groups (Fig. 7a). In addition, genes with high m6A enrichment shared across all three subtypes were identified (Fig. 7b). Hallmark enrichment analysis of m^6^A-enriched genes identified distinct sets of enriched biological programs across the Basal, Classical, and Neutral pancreatic cancer subtypes. In the Basal group, enriched gene sets included those associated with cell cycle regulation, epithelial–mesenchymal transition, and immune and inflammatory responses. In the Classical group, MTORC1 signaling, cholesterol homeostasis, and lipid metabolism-related gene sets were identified. In the Neutral group, enriched gene sets included those associated with KRAS signaling, cytokine-related signaling pathways, and fatty acid metabolism(Fig. 7c). These findings suggest that the biological programs represented by m^6^A-enriched genes differ among pancreatic cancer subtypes.

**Fig. 7.**
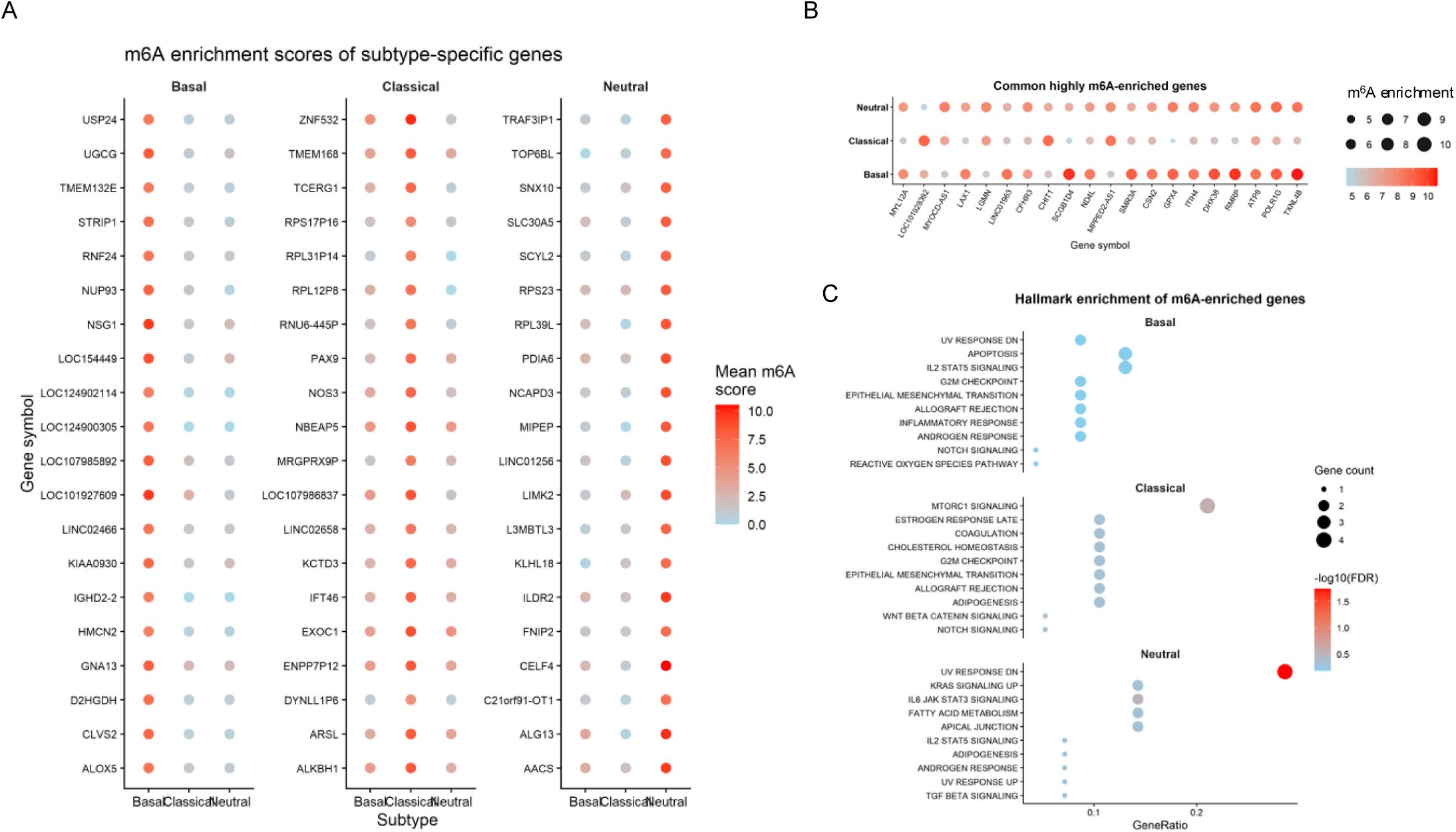
Subtype-specific m^6^A enrichment patterns and associated Hallmark gene sets in pancreatic cancer. **(a)** Identification of genes showing high m^6^A enrichment in the Basal, Classical, and Neutral pancreatic cancer subtypes based on RNA-seq and MeRIP-seq data. **(b)** Identification of genes with high m^6^A enrichment shared among all three subtypes. **(c)** Hallmark gene set enrichment analysis of m^6^A-enriched genes in each subtype.

## Discussion

In this study, RNA-seq and MeRIP-seq were performed on 26 clinical pancreatic cancer samples. Transcriptomic analysis classified the tumors into three subtypes—Basal, Classical, and Neutral—each characterized by distinct Hallmark profiles. MeRIP-seq analysis also revealed relatively strong peak signals on chromosome 19 across all samples. Analysis of m^6^A enrichment in the Basal, Classical, and Neutral subtypes identified both genes with high m^6^A enrichment shared among all three subtypes and subtype-specific genes with high m^6^A enrichment. These findings suggest that the three pancreatic cancer subtypes exhibit distinct m^6^A modification patterns, which may contribute to differences in gene expression.

Hallmark analysis revealed that the relationships between MeRIP-seq scores and gene expression differed among the Basal, Classical, and Neutral subtypes. In particular, distinct trends were observed for WNT_BETA_CATENIN_SIGNALING, NOTCH_SIGNALING, and PI3K_AKT_MTOR_SIGNALING. In the Basal group, increasing MeRIP-seq scores showed negative trends for WNT_BETA_CATENIN_SIGNALING and NOTCH_SIGNALING, but a positive trend for PI3K_AKT_MTOR_SIGNALING. In the Classical group, all three Hallmark gene sets showed positive trends with increasing MeRIP-seq scores. In contrast, in the Neutral group, WNT_BETA_CATENIN_SIGNALING and PI3K_AKT_MTOR_SIGNALING showed negative trends, whereas NOTCH_SIGNALING showed a positive trend. These findings suggest that the association between m^6^A enrichment and gene expression varies depending on the pancreatic cancer subtype, potentially reflecting subtype-specific roles of m^6^A modification in regulating gene expression.

The PI3K–AKT–mTOR signaling pathway plays an important role in pancreatic cancer progression by regulating cell proliferation, survival, and oncogenic signaling. Constitutive activation of PI3K/AKT signaling has been reported in pancreatic cancer cells, and its involvement in cell proliferation through the regulation of NF-κB and c-MYC has been demonstrated^15^. Furthermore, pharmacological inhibition of PI3K/mTOR signaling has been reported to suppress tumor growth in preclinical models of pancreatic cancer^16^. However, the dependence of pancreatic cancer on mTOR signaling varies according to the molecular characteristics of the tumor, with tumors harboring PTEN loss exhibiting particularly high sensitivity to mTOR inhibition^17^. In addition, aberrant activation of mTOR signaling is implicated in metastatic pancreatic ductal adenocarcinoma, and interactions between the MAPK and PI3K/mTOR pathways have been shown to influence therapeutic responses^18,19^. Collectively, these findings highlight the importance of PI3K–AKT–mTOR signaling in pancreatic cancer. In the present study, Hallmark analysis revealed an increasing trend in the PI3K_AKT_MTOR_SIGNALING score with elevated m^6^A enrichment in both the Basal and Classical groups. These findings suggest that increased m^6^A modification of genes associated with the PI3K–AKT–mTOR signaling pathway may contribute to the upregulation of this pathway in the Basal and Classical subtypes of pancreatic cancer.

The WNT/β-catenin signaling pathway plays an important role in pancreatic ductal adenocarcinoma (PDAC) development and progression. Aberrant activation of canonical WNT signaling has been observed in human pancreatic cancer tissues, and inhibition of this pathway suppresses cancer cell proliferation and promotes apoptosis^20^. Furthermore, genetic and pharmacological studies using mouse models have demonstrated that ligand-mediated WNT/β-catenin signaling is required for pancreatic tumor initiation and progression^21^. At the cellular level, autocrine WNT7B signaling promotes β-catenin activity and anchorage-independent growth in pancreatic cancer cells^22^. Moreover, experimental activation of WNT/β-catenin signaling promotes pancreatic tumorigenesis, partly through the induction of CYR61, which contributes to malignant transformation^23^. WNT signaling also contributes to metastatic dissemination, as demonstrated by the ability of WNT2 to enhance anoikis resistance, anchorage-independent growth, and metastatic potential in pancreatic cancer models^24^. Thus, WNT/β-catenin signaling is an important pathway involved in pancreatic cancer development, tumor progression, and metastasis. In the present study, Hallmark analysis revealed an increasing trend in the WNT_BETA_CATENIN_SIGNALING score with elevated m^6^A enrichment of genes associated with this pathway in the Classical group, whereas decreasing trends were observed in the Basal and Neutral groups. These findings suggest that m^6^A modification of WNT/β-catenin signaling-associated transcripts may have differential effects on gene expression depending on the molecular subtype of pancreatic cancer.

The NOTCH signaling pathway plays an important role in pancreatic cancer development and progression. Ligand-dependent NOTCH activation contributes to pancreatic tumor initiation and maintenance, while genetic disruption of NOTCH2 suppresses the progression of pancreatic intraepithelial neoplasia (PanIN) and delays pancreatic tumorigenesis^25,26^. Furthermore, pharmacological inhibition of NOTCH signaling suppresses tumor growth and metastatic dissemination in preclinical models, highlighting its potential as a therapeutic target^27^. NOTCH signaling also supports the maintenance and self-renewal of pancreatic cancer stem cells, which may contribute to tumor recurrence and treatment resistance^28^. In addition, NOTCH signaling in myeloid cells can modulate the pancreatic tumor microenvironment by reducing protumorigenic macrophage infiltration and promoting antitumor immune responses^29^. Thus, NOTCH signaling plays important roles in tumor initiation, cancer stem cell maintenance, metastasis, and regulation of the tumor immune microenvironment. In the present study, Hallmark analysis revealed an increasing trend in the NOTCH_SIGNALING score with elevated m^6^A enrichment of genes associated with this pathway in the Classical and Neutral groups, whereas a decreasing trend was observed in the Basal group. These findings suggest that increased m^6^A enrichment of NOTCH signaling-associated genes may have differential effects depending on the molecular subtype of pancreatic cancer, being associated with increased expression of NOTCH signaling-related genes in the Classical and Neutral groups and decreased expression in the Basal group. These results indicate that the relationship between m^6^A modification and NOTCH signaling may vary across pancreatic cancer molecular subtypes, suggesting that m^6^A-associated regulation of gene expression may contribute to the distinct tumor biological characteristics of each subtype.

Collectively, these findings suggest that m^6^A enrichment is associated with subtype-dependent patterns of gene expression in pancreatic cancer, particularly in the WNT/β-catenin, NOTCH, and PI3K–AKT–mTOR signaling pathways. The distinct trends observed among the Basal, Classical, and Neutral subtypes highlight the complexity of the relationship between m^6^A modification and oncogenic signaling. Although further functional studies are required to establish whether m^6^A modification directly regulates these pathways, our findings provide a basis for understanding the potential contribution of m^6^A-associated gene regulation to the molecular heterogeneity of pancreatic cancer. This study may facilitate the identification of subtype-specific molecular features and provide insights into the development of more personalized therapeutic strategies for pancreatic cancer.

## Data availability

The FASTQ files have been deposited in the Japanese Genotype–phenotype Archive (JGA) under the following accession numbers: Study, JGAS000892; Dataset, JGAD001036. The RIP-seq and RNA-seq data generated in this study, including raw FASTQ files and processed count files, are available in the Gene Expression Omnibus (GEO) under accession numbers GSE353480 and GSE353481, respectively. All other data generated in the present study may be requested from the corresponding author.

## Code availability

The R scripts used for the analyses are provided in Supplementary code S1, and the Python scripts are provided in Supplementary code S2.

## Author contributions

S.M., T.H., H.S., M.Y., T.S., and H.I. designed research; S.M., T.H., Y.S., K.I., Y.A., and H.I. performed experiments; S.M., T.H., H.S., M.Y., Y.S., K.I., Y.W., A.N., Y.A., Mi.K., and H.I. performed the assessment and analyzed data; Ma.K., T.S. H.E., M.M., and H.I. supervised the study; S.M., T.H., H.S., M.Y., and H.I. wrote the paper.

## Acknowledgements

The authors thank the University of Tokyo Center for Frontier Sciences, one of the Integrated Information Analysis Groups of the Platform for Advanced Genome Science (PAGS), for providing RNA-seq and MeRIP-seq services. Computational analyses were partially performed using the NIG supercomputer at the National Institute of Genetics, Research Organization of Information and Systems (ROIS).

## Ethics statement

The study protocol was reviewed and approved by the Research Ethics Committee of Osaka University. Written informed consent was obtained from all participating patients. This study was approved by the Research Ethics Committee of Osaka University (Osaka, Japan; approval no. 23158). Informed consent was obtained from all subjects involved in the study. Written informed consent has been obtained from the patients to publish this study.

## Supplementary Figure legends

Figure S1 Gene expression patterns of the top 100 highly expressed genes across the samples.

Gene expression levels were converted into scores and visualized as a heatmap.

Figure S2 Expression of marker genes for each cell type.

Gene expression levels were converted into scores and visualized as a heatmap.

Figure S3 Effect size analysis of Hallmark gene set scores derived from RNA-seq data.

Forest plots showing Hedges’ g with 95% confidence intervals (CIs) for pairwise comparisons of GSVA scores between the Classical, Basal-like, and Neutral subtypes. Effect sizes were calculated for each Hallmark gene set. Positive Hedges’ g values indicate higher GSVA scores in the first subtype listed in each comparison, whereas negative values indicate higher scores in the second subtype. The vertical dashed line indicates zero effect size.

Figure S4 Effect size analysis of Hallmark gene set scores derived from RIP-seq data.

Forest plots showing Hedges’ g with 95% confidence intervals (CIs) for pairwise comparisons of GSVA scores between the Classical, Basal-like, and Neutral subtypes. Effect sizes were calculated for each Hallmark gene set using GSVA scores derived from RIP-seq data. Positive Hedges’ g values indicate higher GSVA scores in the first subtype listed in each comparison, whereas negative values indicate higher scores in the second subtype. The vertical dashed line indicates zero effect size.

