## Supplementary Information for "Subtype-Specific m⁶A Landscapes Reveal Molecular Heterogeneity in Pancreatic Cancer"

### Slide 1
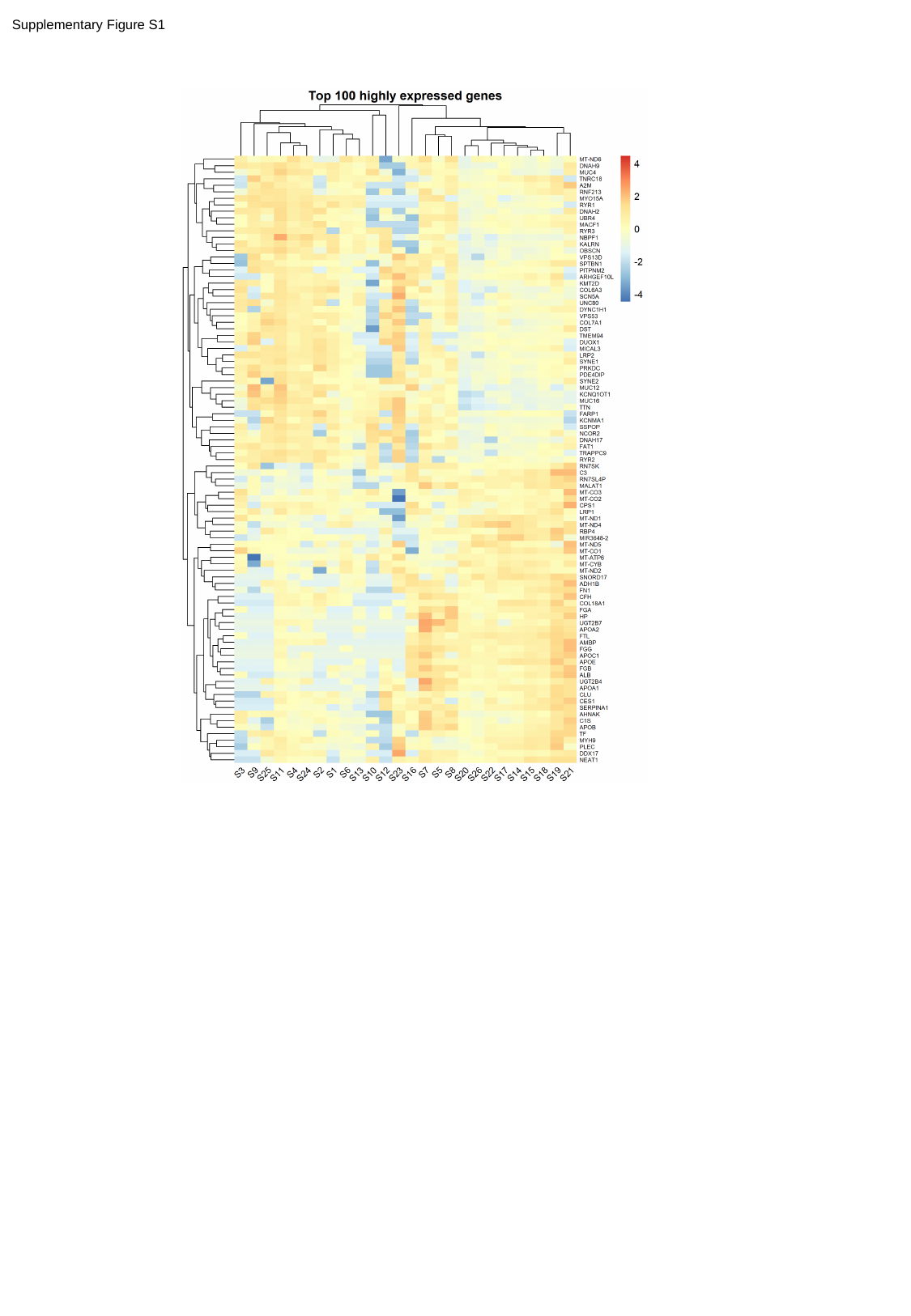

Supplementary Figure S1

### Slide 2
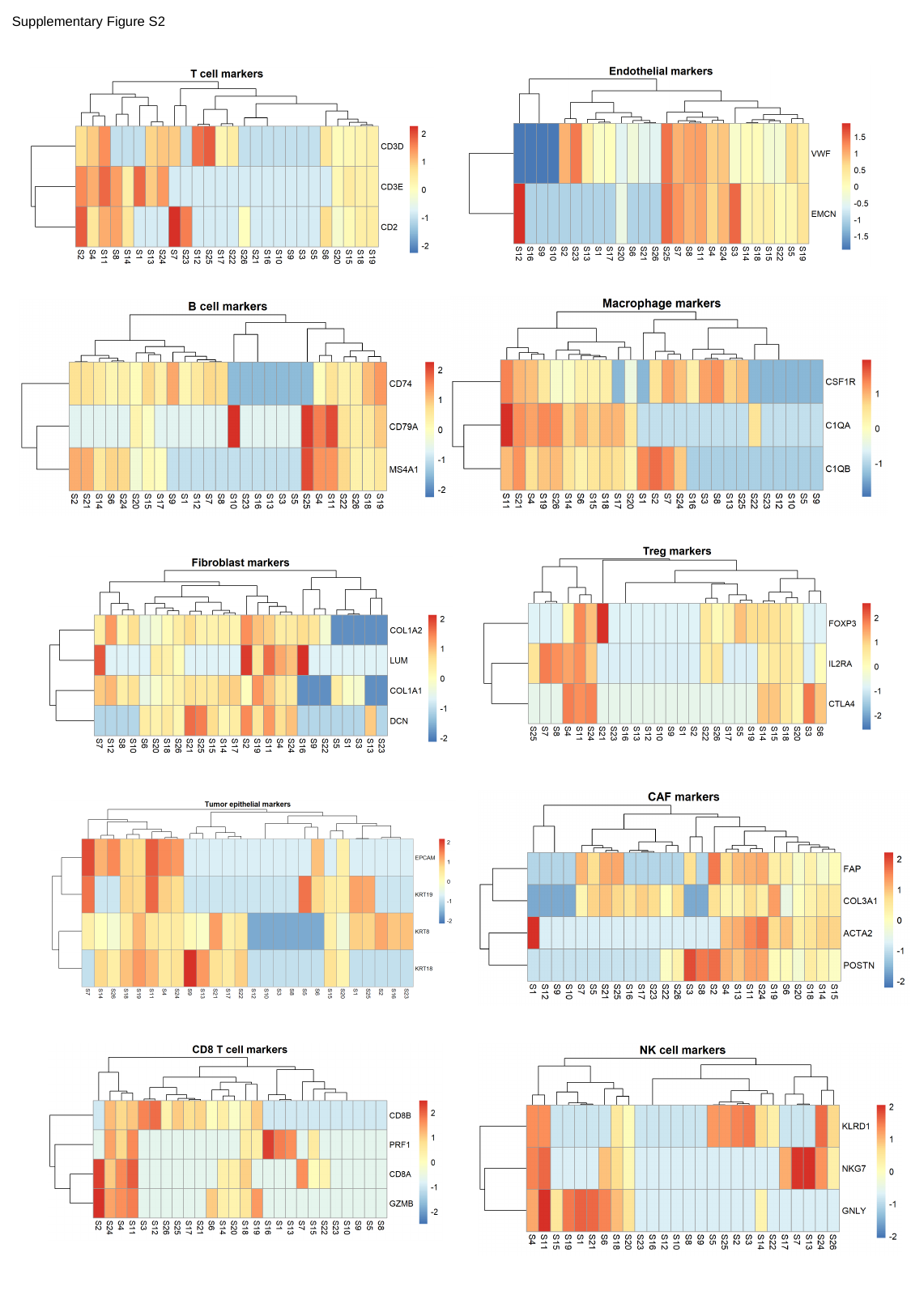

Supplementary Figure S2

### Slide 3
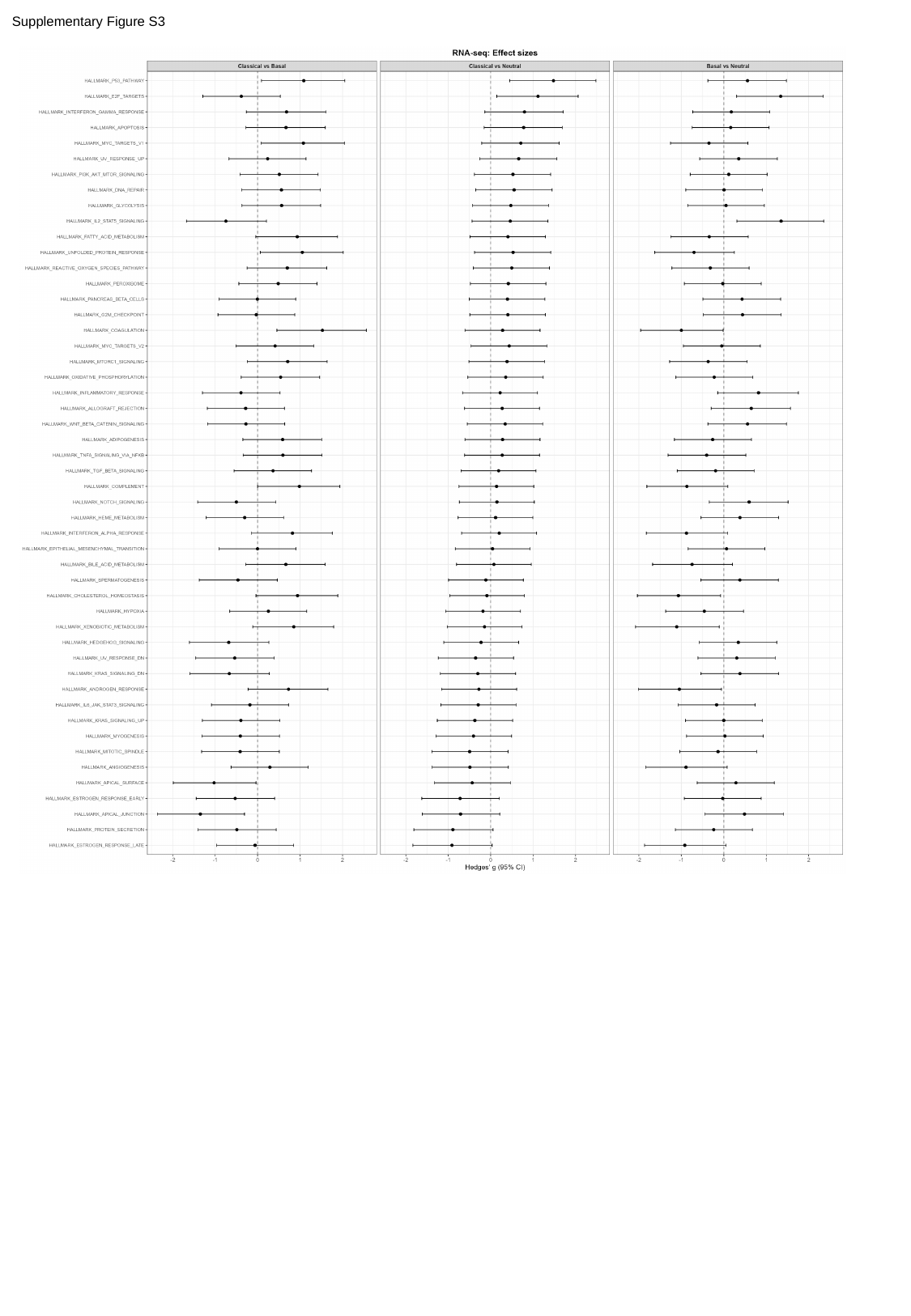

Supplementary Figure S3

### Slide 4
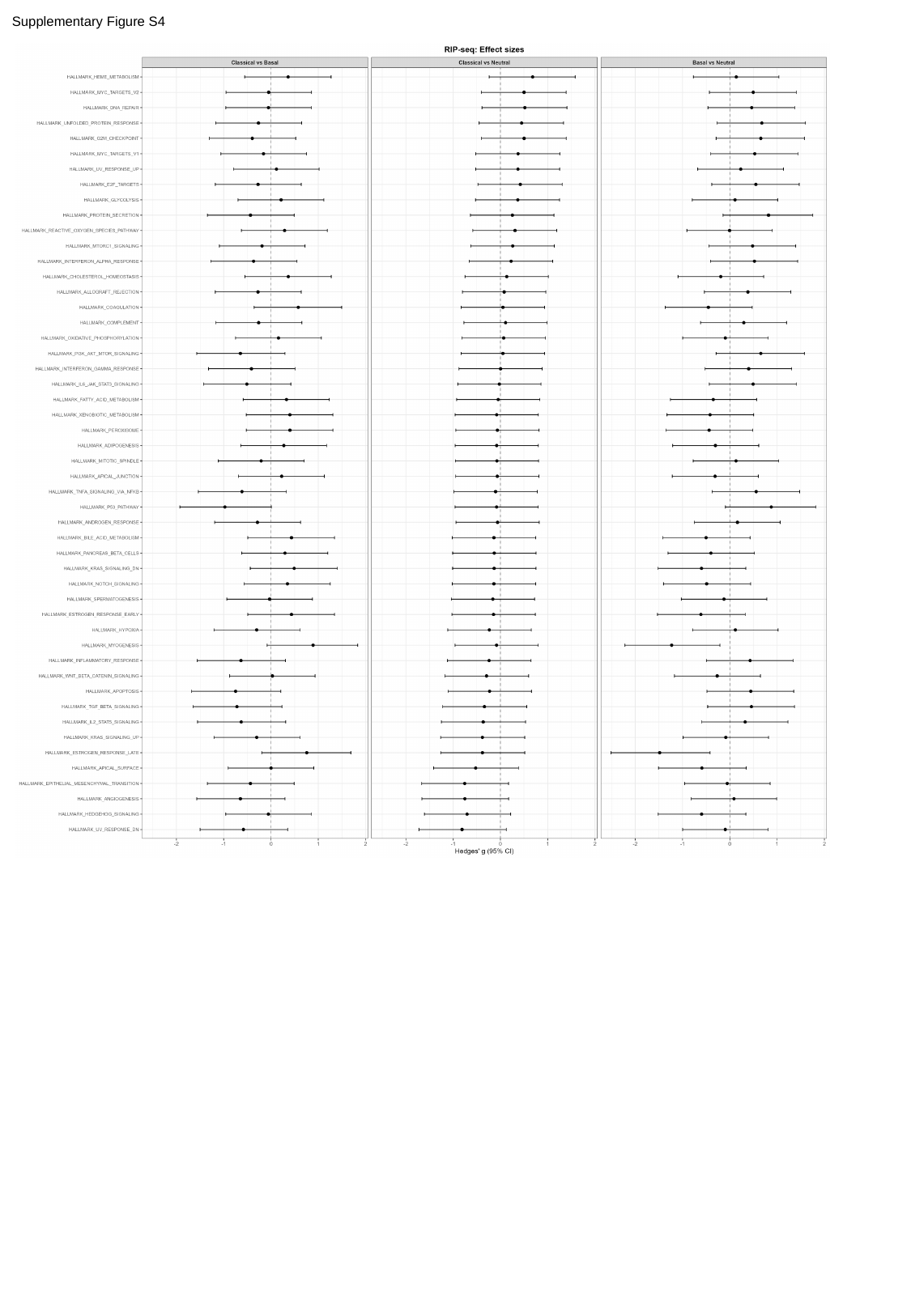

Supplementary Figure S4
